# Modelling *in vivo* skeletal stem and progenitor cell population kinetics

**DOI:** 10.64898/2026.12.08.772368

**Authors:** Spencer Short, Rodrigo García-Tejera, Linus J. Schumacher, Daniel L. Coutu

## Abstract

Skeletal regeneration is known to be mediated by skeletal stem and progenitor cells (SSCs) which play a central role in the growth, maintenance, and repair of skeletal tissue in the postnatal skeleton. However, the majority of SSC lineage tracing studies have been performed in neo- and perinatal models, and limited work has isolated and characterized postnatal SSC populations. The absence of rigorous, quantifiable experimental data of postnatal SSCs has limited our ability to develop and apply approaches to modelling this understudied population. Our group has recently identified a novel self-renewing and multipotent population of SSCs in postnatal mice and report the first application of quantitative imaging cytometry to SSC populations *in vivo*. Herein, we leverage this dataset using a newly developed mathematical model of proliferation kinetics to explore population dynamics and hierarchical relationships of SSCs *in silico*. Our model is validated against biological data and is applied to an aging model, accounting for age-dependent kinetic fluctuations in regenerative capacity with a cell cycle probability modifier. Moreover, the model’s flexible framework facilitates broad application to disease, aging, and regenerative cell populations.

## Introduction

Skeletal stem cells (SSCs) and more broadly, skeletal stem and progenitor cells (SSPCs), play a central role in the maintenance and repair of bone in the postnatal skeleton^1–3^. SSCs are responsible for maintaining chondrocyte and osteoblast populations, and largely comprise the resting zone of growth plates during postnatal development (**Figure 1A,B**). However, the majority of lineage tracing studies characterizing SSCs have been performed on neo- and perinatal models^4–8^, meaning limited information exists specific to postnatal SSCs. Moreover, skeletal imaging studies have been historically limited by technical challenges (i.e., autofluorescence, hardness) associated with bone tissue. Therefore, many traits of postnatal SSCs, such as proliferation kinetics *in vivo*, remain to be established; and many modern analytical techniques have yet to be implemented in this understudied stem cell population.

**Figure 1.**
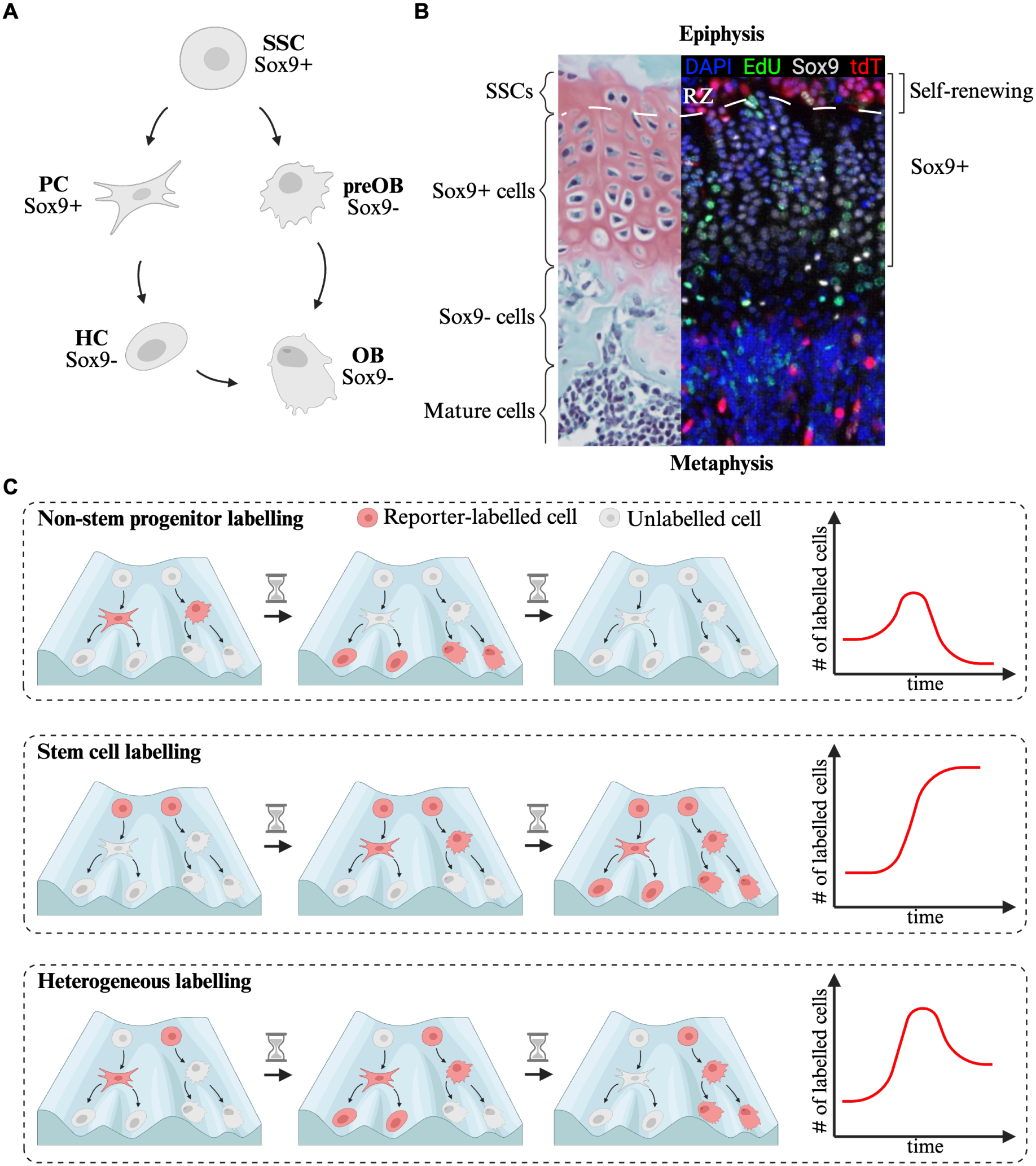
Skeletal stem and progenitor cell lineage and proposed kinetics. Sox9+ SSCs differentiate into mature skeletal cells (chondrocytes and osteoblasts) (**A**). SSC lineage is best visualized in the growth plate of long bones, where maturation is columnar and directional from epiphysis to metaphysis (**B**). Quiescent Sox9+ SSCs located in the resting zone of the growth plate give rise to columns of proliferative chondrocytes, that eventually hypertrophy and/or transdifferentiate into mature osteoblastic cells in the metaphysis. (femoral growth plate of an adult Sox9-CreERT;Ai14 mouse is depicted, two days following TAM and EdU administration). Proposed proliferation kinetics via label propagation in the case of non-stem progenitor labelling, stem cell labelling, and a combined labelling pattern (top to bottom, respectively) of Sox9+ cells (**C**). SSC: skeletal stem cell; PC: proliferative chondrocyte; HC: hypertrophic chondrocyte, OB: osteoblast; RZ: resting zone.

Recent methodological advances in skeletal tissue preparation and imaging have enabled the development of a high-throughput pipeline for rapid quantification of skeletal imaging datasets^9,10^. Applying these techniques, our group has recently acquired the first quantifiable, spatiotemporal data of SSCs^11^. In this work, lineage tracing was performed in Sox9-CreERT2;Ai14 mice in a pulse-chase experimental design labeling Sox9+ SSPCs, which were chased for intervals of 2-, 30-, and 180-days.

This data showed a biphasic kinetic trend, and which we theorized to result from a heterogeneous labelling pattern of Sox9+ self-renewing and non-self-renewing progenitor cells. In the case of homogenous labelling of non-self-renewing cells, although propagation may be observed in the short-term, ultimately the number of labelled cells would decay towards zero over time due to cell turnover (**Figure 1C, top**). Conversely, homogenous labelling of self-renewing cells would result in a saturation curve as labels are propagated downstream indefinitely (**Figure 1C, middle**). Therefore, we hypothesized that progenitors were labelled heterogeneously, meaning both self-renewing and non-self-renewing cells were labelled initially (**Figure 1C, bottom**). We reproduced this trend using mathematical modelling and further investigated label propagation kinetics in simulation.

Mathematical modelling has provided novel insights into cell fate decisions (e.g., self-renewal, proliferation kinetics, and regulatory strategies^12^) of a diverse range of cell populations such as muscle^13^ and nervous^14^ tissue. However, mathematical modelling has not yet been leveraged to study the proliferation kinetics of SSC populations. Herein, we present a flexible modelling framework for exploring cell population dynamics and hierarchical organization, which we apply to simulate *in vivo* SSPC population kinetics. We apply the model to recently reported kinetic data in mice^11^ and predicts the biphasic kinetics observed *in vivo*, revealing novel insights into SSPC population dynamics which would be inaccessible through experimental data alone. We analyze which parameters influence curve shape of label propagation over time, and introduce a modification to the cell cycle in the model which can be adjusted to fit population kinetics of aged mice.

## Results

### Construction of a spatiotemporal SSPC mathematical model

To model SSC proliferation kinetics *in silico* based on lineage tracing data, we conceived a stochastic mathematical model with asymmetric cell division, where stem cell division is self-renewing and gives rise to two daughter cells: one stem cell and one committed progenitor cell. Cells divide in a spatial simulation domain of fixed size, with cell lineages propagating along columns – inspired by the columnar spatial organization of the skeletal growth plate (**Figure 1B**). In this design, each column represents a prototypical lineage hierarchy, wherein vertical position in the simulation domain is indicative of a cell’s relative maturation, with the uppermost cell denoting a self-renewing stem cell from which all downstream cells originate, and the lowermost positions representing terminally differentiated cells which are displaced from the simulation domain upon division of cells in the column above them.

Self-renewal, Sox9 expression, proliferative capacity, and cell death were all incorporated as variables capable of discriminating between subgroups of the broader cell population. With these criteria in mind, a simulation domain was designed comprising four distinct ‘zones’ – each inspired by a phenotypically distinct category of cells capable of unique population kinetics (**Figure 2A**). Zone I contains a pool of self-renewing cells (i.e., Sox9+ SSCs), which retain self-renewal over time and cannot undergo turnover. In Zone I, asymmetric stem cell division results in the creation of a new daughter cell in Zone II, resulting in a downstream shift of all cells in the column underlying this stem cell, while the self-renewed stem cell remains in its niche (Zone I) (**Figure 2B, upper left**). Zone II & III consist of a pool of maturing chondrocytes and osteoblasts, partitioned into two broad stages of differentiation partitioned by their loss of Sox9 expression (**Figure 2B, right**). A division at the boundary of these zones yields a cell in the downstream zone (i.e., intrazone vs interzone division). Lastly, Zone IV represents a reservoir of mature cells (i.e., hypertrophic chondrocytes, osteoblasts, and adipocytes) (**Figure 2B, lower left**). These cells have lost their proliferative capacity but will be retained in their domain until sufficient cell divisions from the preceding zone cause them to exit the domain boundary (mimicking *in vivo* tissue turnover caused by cell death). The relative sizes of the zones were determined mathematically using experimental lineage tracing data^11^ as input (**SI**).

**Figure 2.**
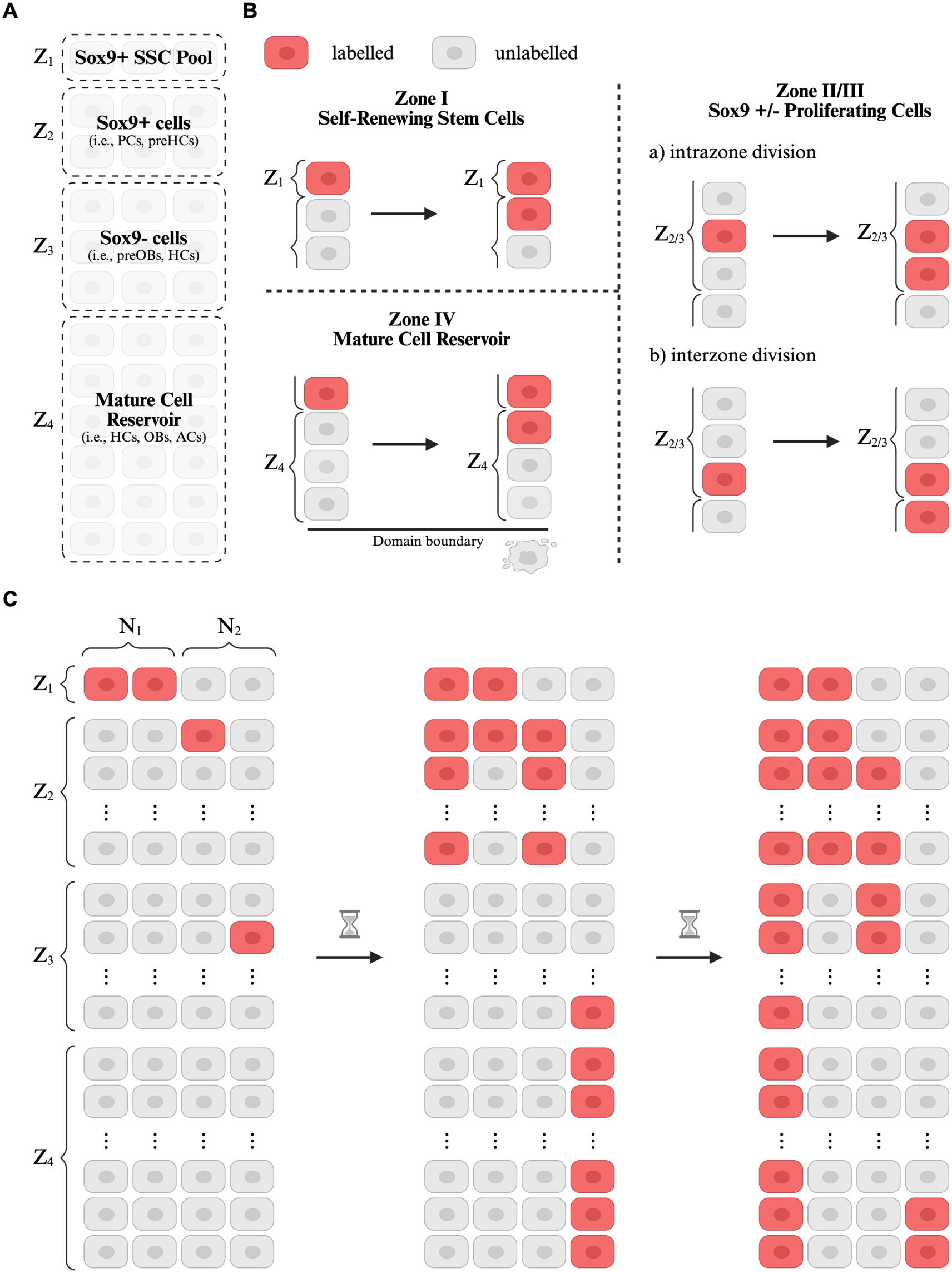
SSPC kinetic model design. Design of the simulation domain was inspired by the spatial layout of a growth plate, in a hierarchical columnar organization pattern (**A**). Cell division events are asymmetric; displacing the downstream cells within a column and yielding unique events in each zone (**B**). Simulations begin by generation of an initial domain with partial, random labelling after which cells stochastically divide, propagating signals downstream of progenitors, depicted in this timelapse (**C**). SC: stem cell; PC: proliferative chondrocyte, HC: hypertrophic chondrocyte, OB: osteoblast, AC: adipocyte.

To measure population kinetics, we then proceeded to simulate propagation of reporter gene expression within the population. The model was initialized by randomized labelling of proliferating cells, followed by stochastic cell divisions, leading to downstream label propagation (**Figure 2C**). Columns of clonal cells form over time as labelled cells propagate, simultaneously displacing downstream cells. Ultimately, Zone I self-renewing cells dictate the long-term labelling fate of downstream cells as the model trends towards a steady state of labelled and unlabelled clones (i.e., columns).

The model workflow is performed as illustrated in **Figure 3A**: 1) Input criteria are entered, comprising the initial quantity of labelled (or) cells (i.e., tdT+) and the percentage of those remaining Sox9+ at the earliest available experimental timepoint (i.e., in our case, two days post-labelling), and simulation parameters; 2) A simulation domain is initialized with randomized labelling; 3) Population kinetics are simulated, based on stochastic cell division; 4) Output datasets are compiled, plotted, and exported for the user.

**Figure 3.**
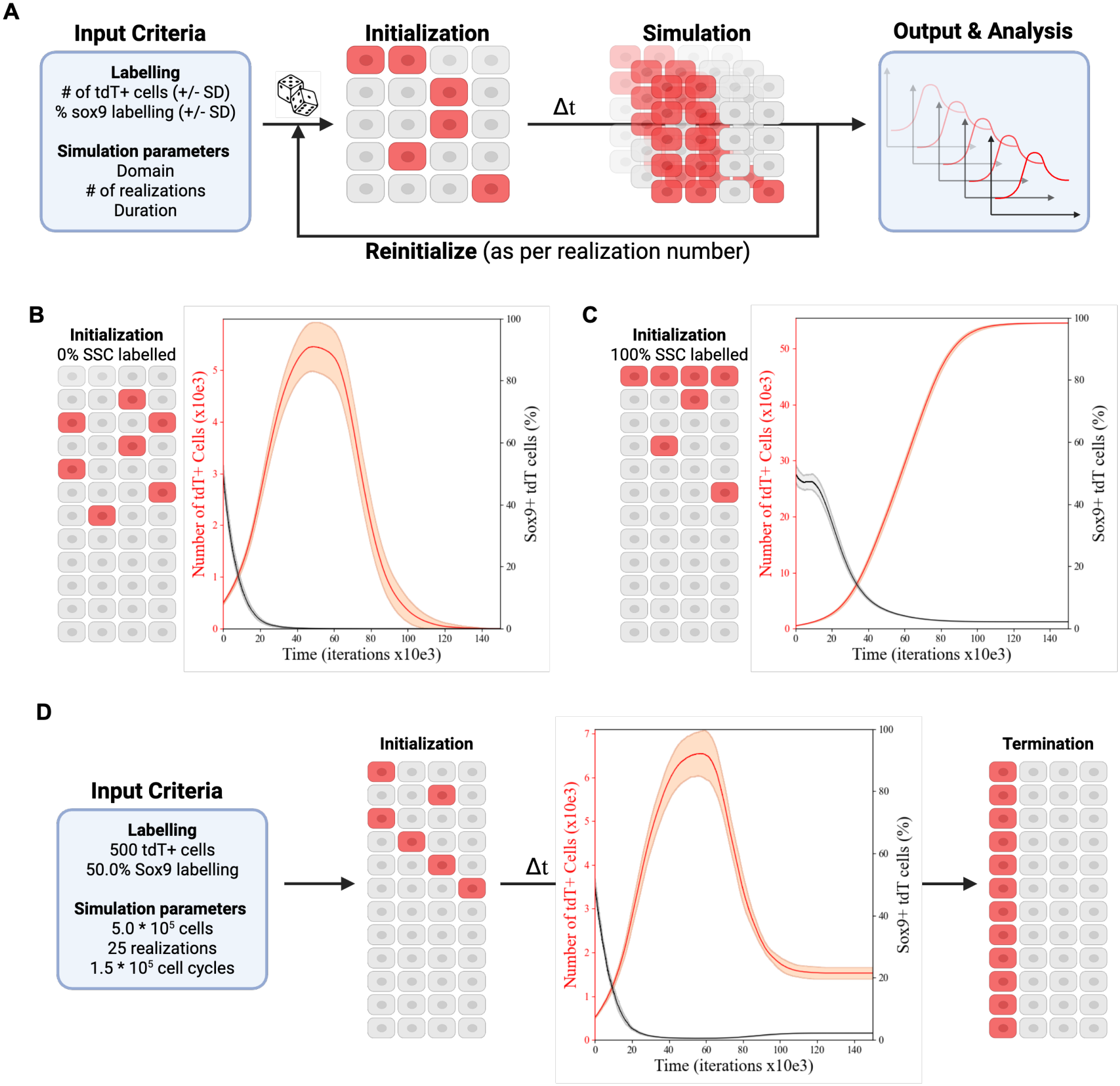
Simulating SSPC population kinetics *in silico*. Mathematical model input is used to generate simulation parameters and initial labelling is randomized. Then, realizations are run iteratively, with output being recorded for analysis once simulation parameters have been met (**A**). Label propagation (red) and %Sox9+ (black) with +/- SD in the case of non-stem progenitor (0% Zone I) labelling (**B**), complete stem cell (100% Zone I) labelling (**C**), and heterogeneous labelling (**D**).

*Biphasic label propagation is indicative of a heterogenous population of progenitors*.

We initially hypothesized that the experimentally observed biphasic trend in our Sox9+ SSPC lineage tracing data was a result of partial SSC labelling, where only a fraction of self-renewing stem cells inherited the label after genetic recombination of the reporter gene cassette^11^. To test this hypothesis, we first sought to test the model’s capacity to predict the theoretical propagation kinetics for two extreme scenarios involving uniform SSC labelling: 0% SSC labelling (resulting in label decay) and 100% SSC labelling (resulting in label saturation). In brief, the simulated model output was successful in predicting the expected outcomes (**Figure 3B,C**). In the 0% SSC labelling condition, in which only non-stem progenitors are labelled (i.e., Zone II & III), the model predicted an initial burst of label propagation, followed by a decay with no remaining label retention (**Figure 3B**). The result is an end-state domain in which no labelled cells are retained as the simulation reaches steady state. Conversely, 100% SSC labelling is marked by a slower initial rise in label propagation, but which continues to increase until saturating in a sigmoidal fashion (**Figure 3C**). As expected, the end-state domain at the termination of this scenario is characterized by complete labelling of all cells in the simulation (as they are all downstream of labelled SSCs).

To test the model’s predictions of a heterogeneously labelled progenitor population, we simulated labelling of 500 out of 5.0*10^5^ cells with 50% of cells being Sox9+ (and 50% of cells in Zone I were labelled) (**Figure 3D**). The model output predicted a biphasic trend in label propagation characteristic of our experimental data, in which there is an initial, rapid rise in label propagation, followed by decrease in signal to a non-zero steady state. Moreover, the predicted %Sox9+ cells in the heterogeneously labelled simulation also most closely fits our observed experimental trend, in which it decays during the initial rise of labelled cells, before stabilizing as the model nears steady state. This contrasts with the simulations of uniform labeling, which display decay and elevated %Sox9+ levels (**Figure 3B,C**, respectively). From this, we can conclude that 1) our model is successful in simulating population kinetics characteristic of our experimental data, and 2) our model supports the interpretation that we are observing a population of heterogeneous progenitors. In addition, the biphasic shape of growth curves remained qualitatively unchanged when varying the number of simulated cells (10^3^-10^5^) and the proportion of those labelled (1.0-20.0%), showing that this feature of the model is robust to the particular choice of model parameters (**Figure S1**).

### Ratio of SSC:SSPC labelling determines steady state

With the biphasic growth curves of our model established, we sought to evaluate the impact of varying labelling and zone proportions on model kinetics. The two key variables received as input are the number of initially labelled tdT+ cells and the percentage of these labelled cells that are Sox9+ (mean +/- SD). To investigate their impact on modelled kinetics, these variables were each varied independently (**Figure 4**).

**Figure 4.**
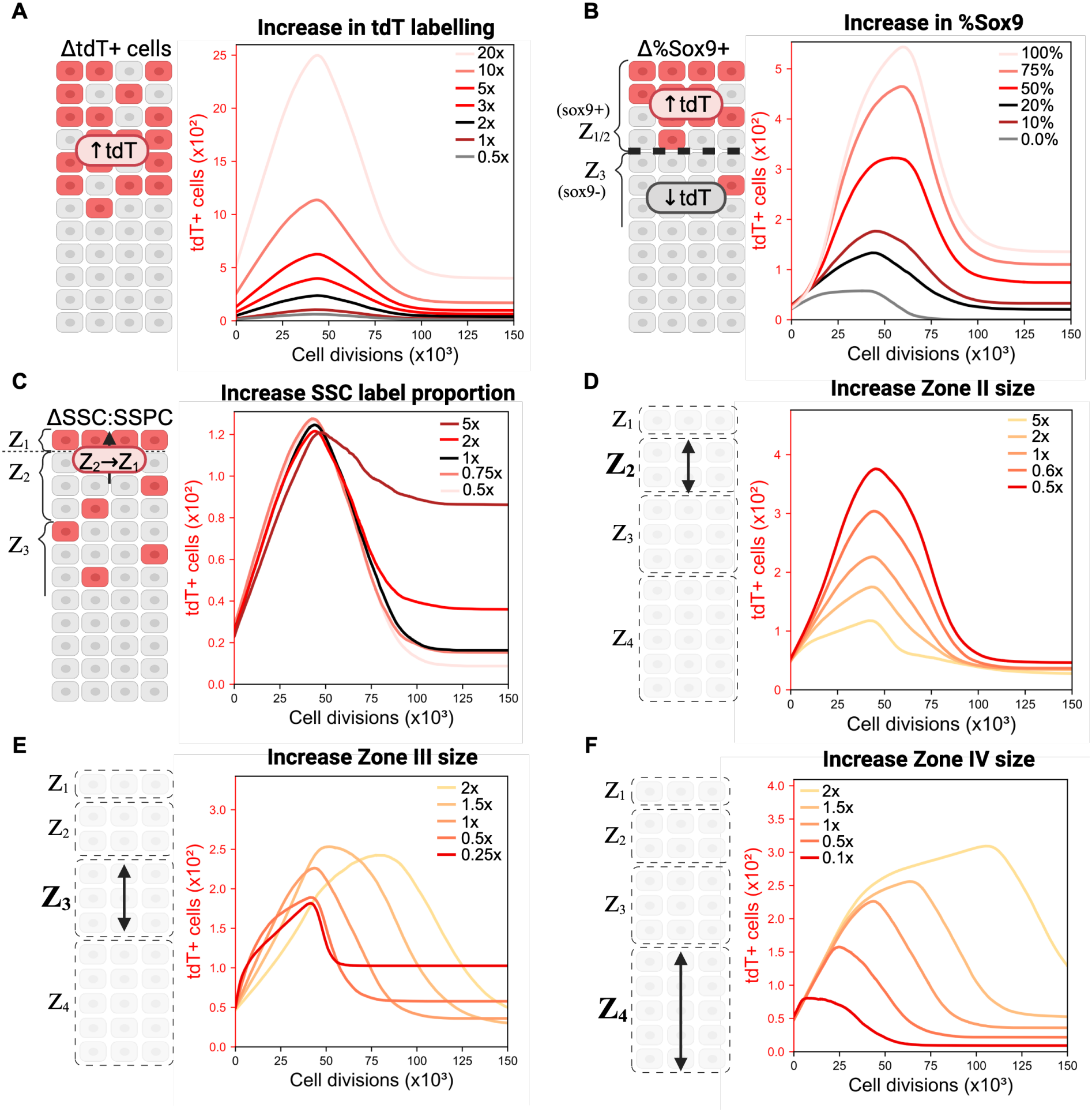
Simulation curve is driven by input criteria, SSC labelling, and zone sizes. *In silico* testing of curve parameters shows that by varying initial tdT signal labelling impacts overall curve magnitude (**A**). Initial sox9% also impacts curve magnitude, although to a lesser degree while inducing a rightward peak shift (**B**). Varying the SSC:SSPC ratio of initially labelling cells drives magnitude of steady state but not peak value (**C**). Changing the zone ratio by modifying the length of zone 2, zone 3, and zone 4 (**D-F**, respectively) induces distinct shifts in curve shape and magnitude.

Raising the tdT labelling at model initialization is analogous to a biological increase in initial labelling. Building from the model conditions of the heterogenous labelling simulation (**Figure 3D**), initial labelling frequency was varied by a factor ranging between [0.5,20]. Varying the number of tdT+ cells resulted in a proportional change both in peak and steady state cell numbers (**Figure 4A**). Varying this tdT+ labelling emphasizes the impact of biological labelling efficiency and/or labelling proportion on the magnitude of observed proliferation kinetics.

In contrast, varying the percentage of Sox9+ (%Sox9) cells at initialization is analogous to how closely related in time the model’s initial condition is to the start of the biological chase. Our earliest biological data point is at two days post-labelling, which already indicates that more than 50% of cells no longer retain their Sox9 label. By increasing the number of cells expressing Sox9 at initialization, we effectively initiate the simulation closer to the true t = 0. Similar to increasing initial tdT labelling, increasing the %Sox9+ cells [0,100%] increased overall curve magnitude; although the increase was somewhat less pronounced (**Figure 4B**). Notably, as %Sox9 nears the upper bounds (i.e., 100% labelling), the relative rise in magnitude decreases. The impact of increasing %Sox9+ cells is most clearly observed when contrasting the 0% and 100% Sox9+ labelling curves, where complete shifting of labels between these regions results in a more than 10-fold increase in peak value (**Figure 4B**: ∼ 50 cells (grey) vs. 500+ cells (light pink)) – despite simulating the same number of labelled cells. Considering the trend observed during complete stem cell labelling (**Figure 3C**), this change in curve shape can be explained by the increasing proportion of labels assigned to SSCs (Zone I) as %Sox9+ increases. These variations highlight the large impact that small changes in chase duration (and accurate estimations of stem cell labelling) can have on population kinetics.

The impact of Cre-driver (i.e., promoter) specificity was investigated *in silico* by altering the labelling proportion of cells labelled between Zones I and II. In our baseline model, tdT labelling is proportionally distributed between Zones such that all Sox9+ cells have an equal chance of labelling. When we alter the proportion of labels reserved for SSCs (Zone I), our model can effectively simulate the impact of having a Cre-driver which is more (or less) specific for self-renewing cells (**Figure 4C**). Interestingly, increasing this SSC:SSPC ratio resulted in a marked rise in steady state and a negligible impact on peak value. The increase in self-renewing cells was proportional to the increase in steady state value (an increase in Zone I cells by a factor of 5 also increased steady state value by the same proportion). This observation highlights that the promoter specificity (or *ratio*) of stem cells to labelled cells in our model determines curve steady state levels.

The proportional length of the four columnar zones was determined mathematically based on experimental data (**SI**). These proportions are mathematical representations of cellular heterogeneity within clones arising from SSCs (i.e., how many and what phenotype of daughter cells of SSCs exist). To evaluate the effect of zone proportion on simulation output, each zone’s length was varied while keeping the others unchanged. Modifying these zones’ proportional size had distortive effects on curve shape, peak magnitude, and steady state (**Figure 4D-F**). Notably, increases to Zone IV length saw a dramatic change in the time (i.e., number of cell divisions) required to reach peak magnitude (**Figure 4F**). The size of Zone IV determines the fraction of time a cell remains in a differentiated and non-dividing state prior to turnover, leading to a dramatic increase in label retention driving curve shape. These results emphasize that both quantity and maturation rate (and corresponding distribution) of a stem cell’s downstream clonal progeny drive proliferation kinetics within a population.

### Model accurately predicts population kinetics observed in biological data

With our SSPC mathematical model tested and validated *in silico*, we sought to test its predictive power against *in vivo* experimental data. The pulse-chase biological model used to derive our kinetic data consisted of Sox9-CreERT2;Ai14 mice pulsed with 4-hydroxytamoxifen (4-OHT) at 8-weeks-old (P56) to induce tdTomato (tdT) labelling of Sox9+ SSPCs followed by chase lengths of 2-, 30-, and 180-days (**Figure 5A,B**)^11^. Using mean (+/- SD) number of tdT+ cells observed after the two day chase interval as initial conditions, population kinetics were simulated over time. The model accurately predicts the transient changes in biological propagation of tdT+ cells (**Figure 5C**). These results support our experimental findings of the existence of a self-renewing Sox9+ SSC population – labelled using the Sox9-CreERT;Ai14 model.

**Figure 5.**
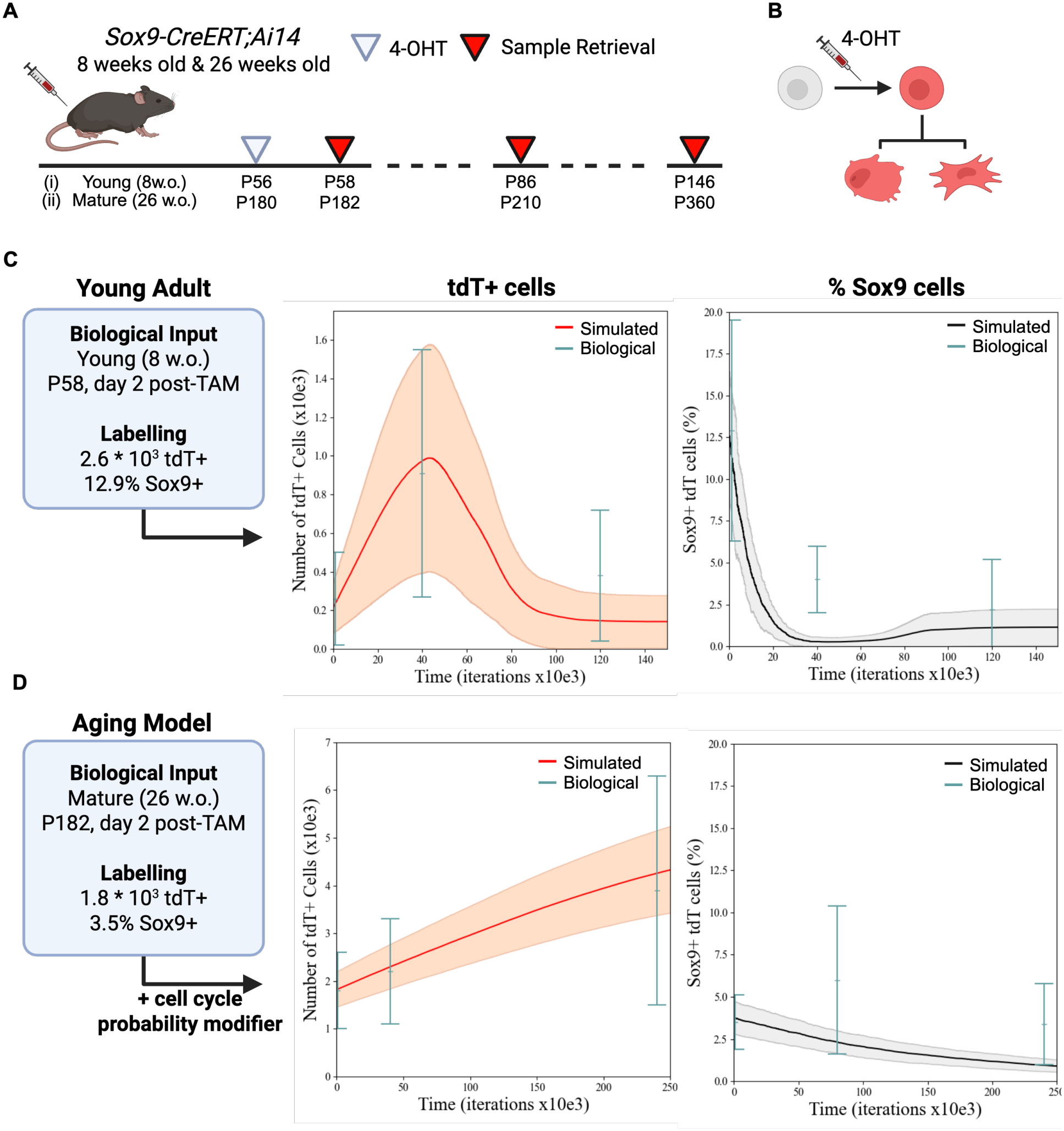
Mathematical model predicts experimentally observed label kinetics. Using biological data at day two of pulse-chase as the initial condition (tdT+ and Sox9+tdT+ labelled cells (mean +/- SD), **A,B**), the model accurately predicts label propagation magnitude observed at 30 and 180 days and Sox9% at 180 days (**C**). Model can accurately estimate aging SSC populations with implementation of an age-dependent cell cycle probability (**D**).

The SSPC modelling results also suggest that experimental label retention observed at day 30 is representative of peak label abundance within the experimental chase interval. Notably, a close similarity between experimental and simulated peak values at day 30 was observed – data that was not used in the construction of the mathematical model (**SI**). The percentage of Sox9+ cells was also simulated over time, and although underestimated at peak label abundance, was accurate at steady state (**Figure 5C, right**). These results validate the model’s capacity to estimate label propagation at peak and steady state values of biological data.

### Varying cell cycle accounts for differences in aged models

To investigate and identify age-dependent variables impacting SSPC proliferation kinetics, the model was applied to experimental data of skeletally mature mice. To do so, *in vivo* data for an aged cohort of 26-week-old Sox9-CreERT;Ai14 mice (having undergone a synonymous pulse-chase study) was input (tdT+ & Sox9% as mean +/- SD) into the model to contrast with young adult simulations (**Figure 5A, ii**). By 26 weeks of age, murine skeletal tissue differs substantially in its morphology, including a significantly shorter growth plate, slowed limb elongation, and curbed cellular proliferation^15–17^. We anticipated that applying an unaltered model to aged data would be unsuccessful in predicting proliferation kinetics, which was ultimately the case (**Figure S2A**). This change in kinetics is apparent from the biological data itself, which is no longer indicative of a biphasic trend. Therefore, we sought to determine which model parameters would explain the observed experimental differences in aged mice.

Inspired by the morphologically distinct growth plate in aged mice, we reasoned that the quantity and maturation rate of SSC daughter cells might explain age-dependent changes in proliferation kinetics. To account for this, zone proportions were recalculated based on the aged experimental data, but the resulting zone proportions were biologically implausible with Z3 exceeding a plausible fraction of the model, particularly in contrast to Z4 (Z1-4 ratio was 1:5:165:5). Importantly, this invalidity highlights that aging SSC models do not result from changes in SSC clonal capacity (i.e., viable SSCs do not drastically change in capacity). Moreover, the aged biological data demonstrates propagation kinetics uncharacteristic of the biphasic growth observed in younger populations (at least over the time period of observation) – requiring a different modification to the SSPC model parameters to account for this change.

Regenerative losses are expected in SSC pools of aging models, which show reduced proliferation and differentiation potential with increased age^15–17^. Our aged data is consistent with this, demonstrating decreased rates of label propagation and Sox9 expression – implying that proliferation may be occurring at a reduced rate in aged SSC progenitor pools. To account this phenomenon in the model, we reduced the likelihood of cell divisions per unit time within SSCs and proliferative cells. Exploratory analysis indicated that reducing division rate by an order of magnitude showed a promising trend and partially fit the biological data (**Figure S2B**). To establish a parameterisation for the data at hand, we calculated the differences in rate of change in label propagation between day two and day 30 for young and aged biological data to differ by a factor of 16.25 between young and aged mice on average. Reducing the cell division parameter by this factor yielded a simulated trend which matched closely with biological data for all time points (mean +/- SD) (**Figure 5D**).

## Discussion

We have presented the design, development, and validation of a novel kinetic model applied to a Sox9+ SSPC population. We explored model behaviour *in silico* by predicting propagation kinetics of stem, non-stem, and heterogeneous cell populations. Subsequently, we tested performed parameter testing which identified SSC labelling efficiency (i.e., SSC:SSPC ratio) as the major contributor to long-term label retention. Our model was then compared to biological data, supporting the existence of a Sox9+ SSC population in postnatal tissues^11^. Lastly, by challenging our model with aged data, we identified cell cycle probability as a key parameter to accommodate age-dependent biological variations, which accounts for the differences observed experimentally.

Our model is useful in highlighting the pitfalls of interpreting kinetic data without thorough examination. When 0% of stem cells are labelled (**Figure 3B**), the model suggests that a biphasic kinetic trend will still occur, ending in slowly decaying label retention over time. This is important to keep in mind when evaluating biological results, as without sufficient chase intervals, the amount of labelling observed may be artificially inflated and not a true representation of ‘steady state’ labelling. Mature cell turnover rates also vary widely^18,19^, further impairing estimations of proliferation rate in practice. We observed in proliferation kinetics not apparent without lengthy chase intervals (up to 6 months), which emphasizes the attention that should be placed in ensuring chase lengths are specifically tailored to cell lineages under study. Furthermore, additional markers should always be integrated into experimental designs to corroborate biological findings, such as dual lineage tracing (e.g., EdU) or immunolabelling.

One of our more interesting findings was the observation that increasing initial labelling would not result in a saturating curve. Although increasing initial tdT labelling using our model (**Figure 4A**) did predict the (expected) increase in labelling, the biphasic trend did not saturate and simply increased proportionally in magnitude. This result emphasizes the importance of Cre-driver (i.e., promoter) specificity in predicting cell proliferation trends. Although greater labelling of stem cells would result in an end state of greater magnitude, since all labelled cells would proliferate (and a proportional amount of those would be non-stem progenitors), a biphasic curve will almost always appear. The theoretical exception to this may be when 100% of stem cells are labelled, and from day zero onwards, such a great proportion of progenitors are labelled that the curve has no opportunity to display a biphasic peak, however, this is a hypothetical scenario and not realistic in practice. In fact, our manipulations of SSC:SSPC ratio indicate that curve saturation is driven by labelling specificity to self-renewing stem cells, which dictate steady state. In the context of Sox9+ SSPCs, taking our data and simulation results together indicates that Sox9 is a promoter with low specificity for SSCs, and the majority of labelled cells are early progenitors which have lost their capacity to self-renew. This observation provides an interesting opportunity for future experimentation, as performing synonymous lineage tracing experiments for different promoters (e.g., for SSCs, Sox9 vs col2a1 vs Aggrecan) would offer insight into the specificity of these promoters for a given self-renewing population^20^.

Together with our experimental data^11^, our mathematical model has provided *in silico* evidence supporting the existence of a self-renewing Sox9+ SSC population in postnatal mice. Inputting biological data from the earliest available time point (day two), our model demonstrated the same biphasic population kinetics observed experimentally – defined by the presence of a persistent, self-renewing subpopulation of cells which drive curve shape.

When applying our model to an aging murine model, cell cycle probability was found as the parameter capable of fitting the model to experimental data. Incorporating this parameter was successful in fitting the curve to our experimental data, supporting the observation that proliferation rate (i.e., label propagation) appears to be significantly slowed in aged models. Aging biological models are impacted by a wide array of intersecting contributing factors such as the depletion of the stem cell pool, niche degradation, cellular senescence, slower tissue turnover, chronic inflammation, and other environmental factors^15–17^. The cell cycle probability parameter implemented here represents consolidation of aging effects on SSCs, which contribute to an overall decrease in SSPC population kinetics. We expect this cell cycle parameter will be useful when examining dysfunction in future aging or pathological SSC studies as a method of comparison with healthy age-dependent changes to function.

To our knowledge, this is the first application of mathematical modelling kinetics in SSPCs and skeletal tissues. Although several mathematical models of skeletal tissues exist, these largely center around physical metrics of bone such as force distribution and tissue mineralization^21–23^. Spatiotemporal quantification of SSPCs has largely remained limited by difficulties associated with imaging bone (i.e., autofluorescence, preserving tissue architecture, etc.). Our group has pioneered postnatal SSC lineage tracing using quantification of whole bone sections^11^ which has provided sufficient data to develop and test our mathematical model. However, limited availability of quantifiable data hinders the ability to fine-tune the model and test its capacity against a wider array of datasets. As a result, our model represents a first look at the potential for simulating skeletal population kinetics *in vivo*, with room for iterative improvement as more data becomes available in the coming years. Our hope is that this model serves as a framework for future investigations into skeletal tissue proliferation kinetics in healthy, aging, and disease models.

The SSPC is not without limitations. Firstly, our model has made several assumptions which limits our ability to make our conclusions on SSPC populations. By excluding multipotency, symmetric divisions, and a dynamic simulation domain (accounting for what is growing tissue), individual cell lineages, stem cell expansion/exhaustion, and tissue growth cannot be evaluated. In addition, *in silico* manipulation of Zone III & IV proportion indicates that increases to their size will broaden the width of peak proliferation, this has not been biologically validated due to a lack of available temporal data. This limits our model’s ability to confidently estimate fluctuations about peak propagation, however, as quantitative SSC data becomes more available this can be incorporated into future versions of the model. Therefore, our model remains limited to population-level and outcome-oriented conclusions; largely a result of data scarcity.

Although conceptually inspired by growth plate anatomy and rooted in SSPC kinetics, our model is general in its design and remains applicable to study a wide range of cell populations and models. The domain partitioning strategy design of this model is broadly applicable to non-SSC proliferative cell populations – self-renewing or otherwise. In the context of Cre-loxP models, provided quantitative data on Cre-driver (i.e., promoter) expression – with at least one additional developmental marker – this model enables domain partitioning of a cell population and simulation of proliferation kinetics. We expect this could include models of disease, aging, and regeneration.

In summary, we present a novel, predictive model of *in vivo* SSPC proliferation kinetics. This model is simple in its design and is predictive of experimental cell kinetics with limited variables and inputs. This includes uniform cell cycle, asymmetric cell division, and a fixed simulation domain. Despite its simple design, the model is able to factor in self-renewal, genetic marker expression, proliferative capacity, and cell turnover through domain partitioning. It is our hope that this work in pioneering SSPC kinetics inspires the development of more sophisticated models as the availability of quantifiable data grows – in skeletal tissues and beyond.

## Supplementary Information

**Figure S1.**
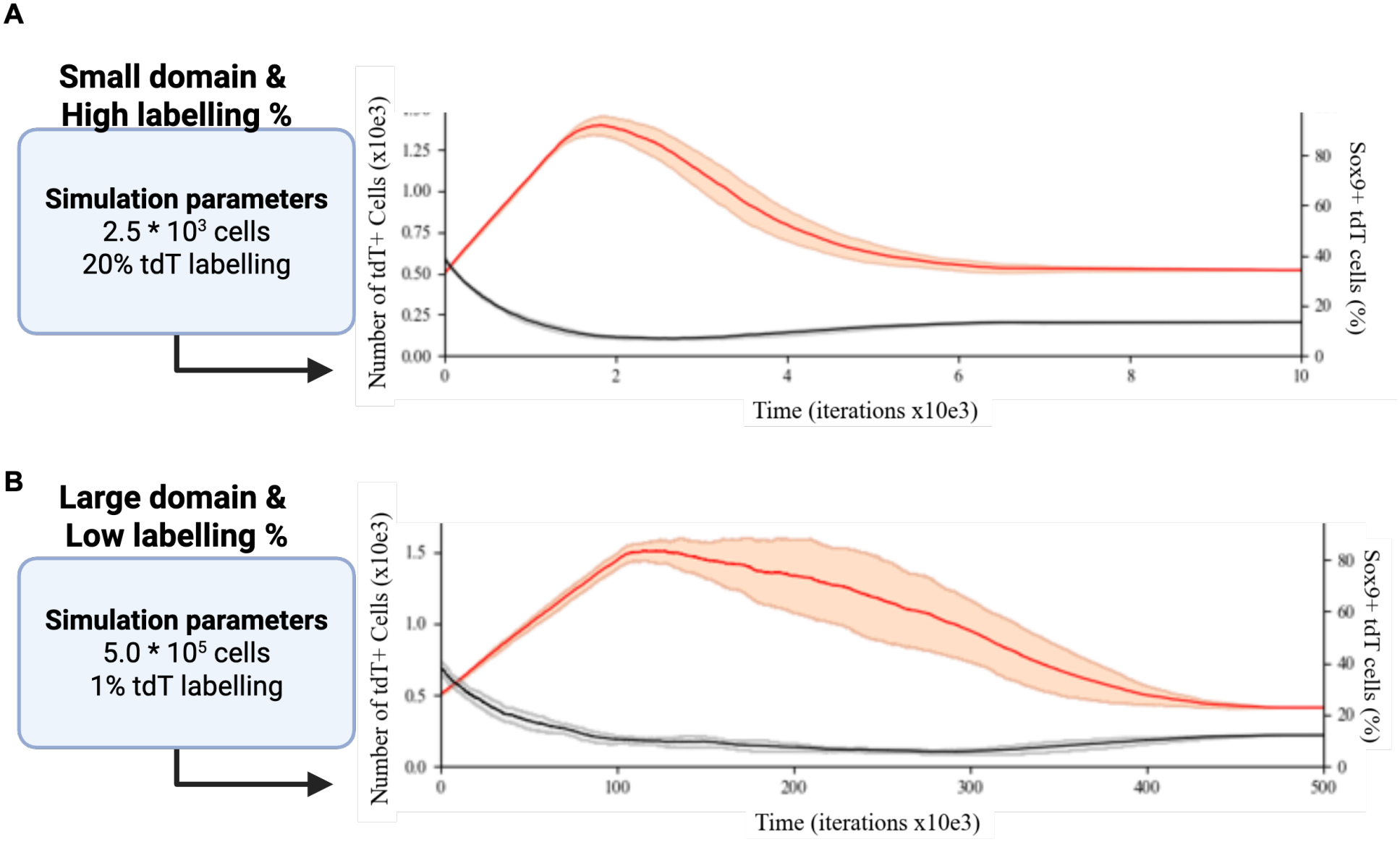
Simulated kinetics as domain size varies. Domain size was varied between 2.5 * 10^3^ (**A**) and 1.6 * 10^5^ (**B**) discrete cells, with labelling frequencies of 1.0% and 20.0%, respectively. As shown, the observed biphasic trend remains largely unchanged as domain size (and labelling proportion) vary, barring simulation length to reach steady state and variations in SD.

**Figure S2.**
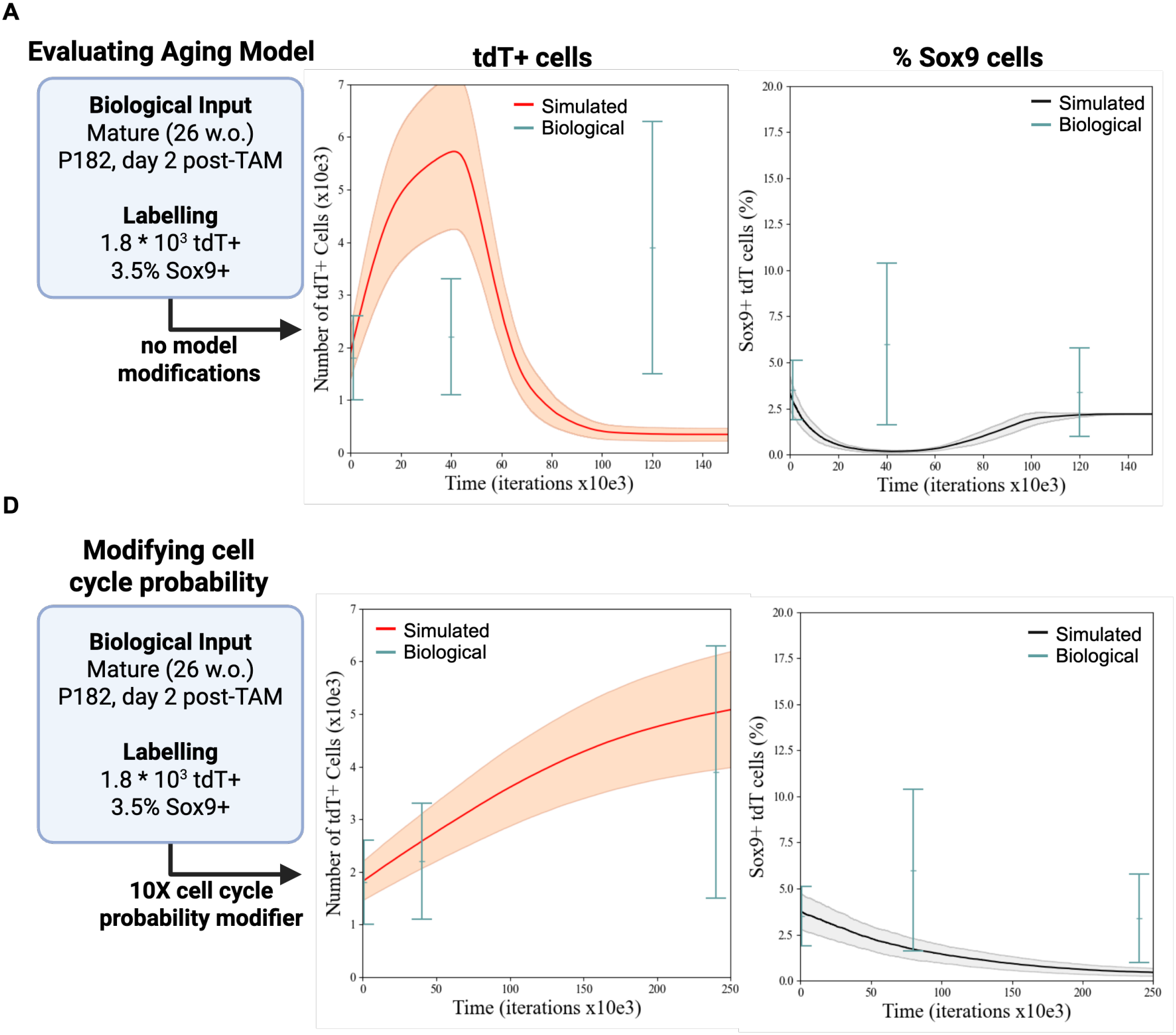
Simulation output for supplementary parameter modifications. Inputting day 2 biological data for 6-month-old mice cohort as simulation starting conditions does not match trend or magnitude of tdT label propagation or sox9% (**A,B**). Cell cycle time was slowed by an order of magnitude (10x) (**C,D**).

### Calculations to establish zone proportionality

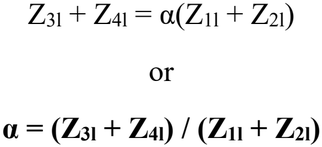

where α is a constant and Z_1l_ = 1

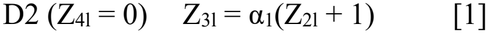

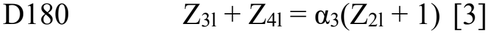

inputting [some of] our known values, we find

α_1_ = 87.1/12.9 = **6.75**

α_3_ = 97.8/2.2 = **44.5**

From [1] we find: **Z_3l_ = 6.75(Z_2l_ + 1)**

Subbing [1] into [3]: **Z_4l_ = 37.75(Z_2l_ + 1)**

If Z_2l_ = 5, then:

Z_1l_:Z_2l_:Z_3l_:Z_4l_ = 1:5:40.51:226.2

Rounding to whole numbers gets:

Z_1l_:Z_2l_:Z_3l_:Z_4l_ ≈ **1:5:41:226**

